# HOT-POT: guiding the acquisition and analysis of live imaging data to infer translation kinetics

**DOI:** 10.64898/2026.12.11.773240

**Authors:** Sophie Theis, Pierre Bensidoun, Mounia Lagha, Timothy E Saunders

## Abstract

Imaging-based techniques such as the SunTag/scFv system allow the monitoring of translation of single mRNA molecules in living systems. Yet, translating such observations reproducibly into quantifiable kinetic parameters of translation (*e*.*g*., initiation and elongation rates) remains challenging. Here, we present a computational framework, *HOT-POT*, applied to *in silico* and *in vivo* data, to enable parameter estimation of the translation kinetics in live cells. *HOT-POT* offers a simple way to determine the parameters for the most reliable estimation using *in silico* tracks of translation. We demonstrate that our approach is valid across a range of reporter tag and protein sizes, even when the protein is smaller than the reporter tag. We show that analysis of short tracks leads to a systematically higher elongation rate than expected. We tested our framework against published data from *Drosophila* embryos and mammalian cells. Overall, *HOT-POT* provides a powerful and accessible framework to enable estimations of translation kinetic parameters from live imaging data and provides a tool for rationally determining experimental imaging parameters prior to data collection.

## Introduction

At the site of translation, ribosomes read the input mRNA and synthesise a new peptide via three distinct steps: initiation; elongation; and termination (Jackson et al., 2010). To visualise translation in real time with high spatial and temporal resolution, single molecule nascent chain imaging approaches have been developed, such as SunTag or ALFATag (Schmidt et al., 2020; Boersma et al., 2019; Morisaki et al., 2016; Pichon et al., 2016; Wu et al., 2016; Wang et al., 2016; Yan et al., 2016). Similar to the MS2/MCP system for RNA visualisation, these approaches insert an array (e.g. SunTag or ALFATag) that will be recognised by a detector (scFv for SunTag peptide) coupled to a fluorescent protein (Fig 1A). This enables direct observation of nascent protein synthesis on single mRNA molecules, with the fluorescence of these polysomes increasing during the progression of translation (Pichon et al., 2016; Tanenbaum et al., 2014; Wang et al., 2016; Wu et al., 2016; Yan et al., 2016). These methods have now been extended to multicellular organisms such as *Drosophila, C*.*elegans* and zebrafish embryos (Dufourt et al., 2021; van der Salm et al., 2025; Bellec et al., 2026).

**Figure 1.**
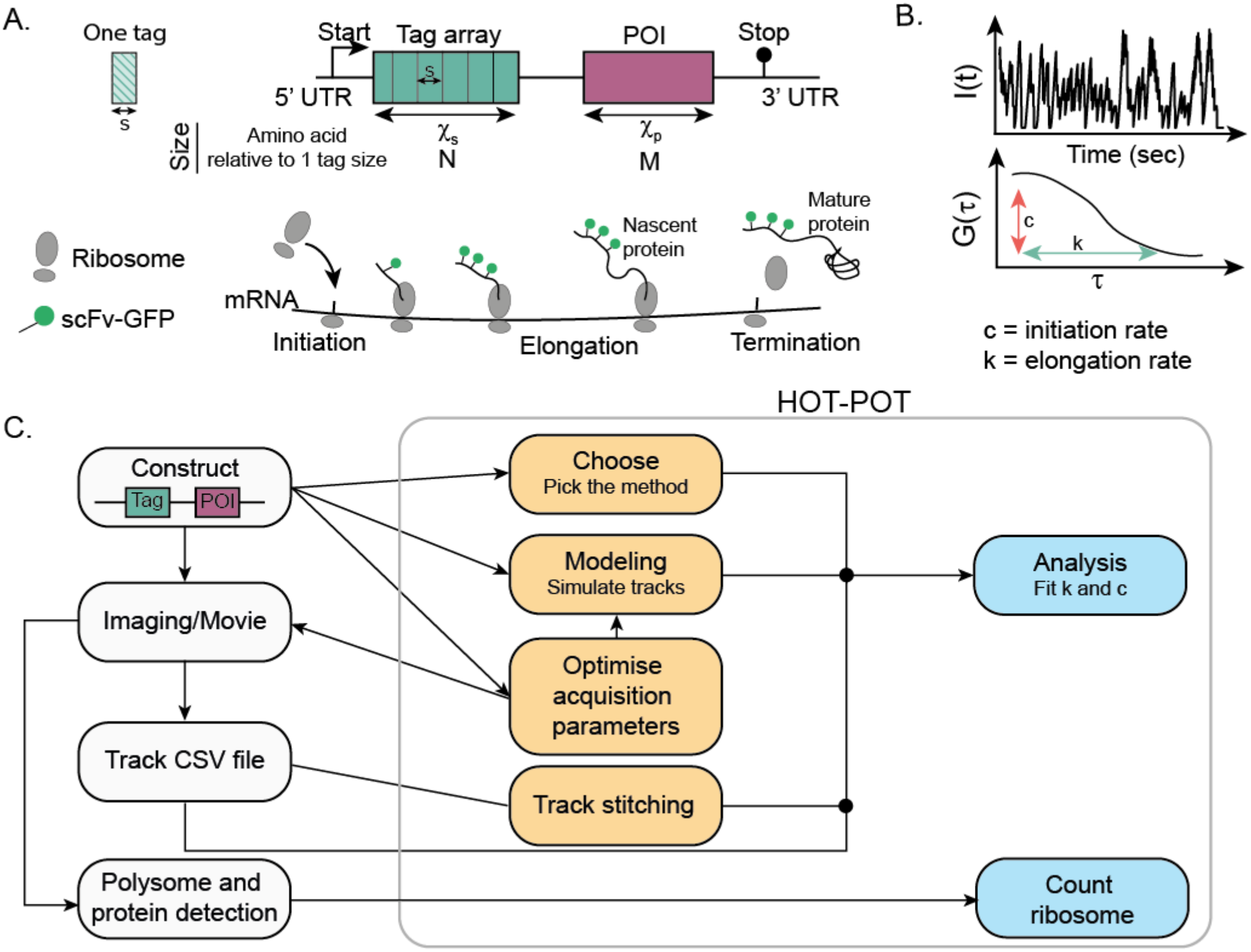
*HOT-POT:* A toolbox for reliable translation parameter estimation. **A.**Top: Schematic of the tag reporter mRNA. Bottom: Schematic of the protein translation process using a tag reporter system. **B**. Top: Total fluorescence intensity *I*(*t*) of one polysome. Bottom: Autocorrelation curve generated from *I*(*t*). **C**. Presentation of *HOT-POT* workflow.

Interpreting live imaging of translation into quantitative estimates of kinetic parameters is challenging, for both technical and biological reasons. The technical challenges derive from the nature of the measurements. Kinetic parameters are inferred from fluctuations of the fluorescence signal over time, and these fluctuations must be observed over a sufficiently long period to be usable. This requires following single, rapidly moving molecules for tens of minutes, which requires imaging systems that combine high acquisition speed with low photobleaching. Even in this case, it is still challenging: the signal is noisy; molecular crowding can obscure individual translation sites; and polysomes can move in and out of focus or cross paths with neighbouring polysomes, and this can increase the tracking error. The biological challenges derive from the translation process itself. Initiation, elongation and termination are not independent, and changes in one can affect the others. For example, slow elongation rates can result in ribosome queuing, which then limits new translation initiation. A robust inference of kinetic parameters requires the integration of these multiple factors (Yan et al., 2016).

A range of simplifying assumptions, such as uniform ribosome distribution, a constant ribosome speed, and an immediate release of the nascent protein, have been proposed to make parameter estimation easier. However, as we highlight below, these assumptions can often lead to errors in parameter estimations. To resolve this issue, we have developed an analytical pipeline, embedded in a user-friendly interface, named *HOT-POT* (Highly resolved

Observation and Tracking of PrOtein Translation). This interactive framework enables kinetic parameter estimation from live imaging of translation.

Simulation frameworks such as rSNAPsim and signal processing analysis of fluorescence fluctuations have established the theoretical basis for interpreting live imaging of translation data (Aguilera et al., 2019; Coulon and Larson, 2016; Larson et al., 2011). *In silico* simulations supported the use of autocorrelation approaches to approximate translation kinetic parameters (Aguilera et al., 2019). Here, we utilise this foundation to design a tool for optimising track length, frame interval, fitting equation and pooling for a specific construct. In particular, we provide practical guidance on how the translation reporter, imaging parameters, and analysis choices bias kinetic estimates for a given construct.

*HOT-POT* combines a stochastic model of polysome fluorescence with autocorrelation analysis of fluorescence intensity traces recorded at translation sites to estimate translation initiation and elongation rates. To test the robustness of these estimates, we use simulated tracks generated under known conditions. As the ground truth of these tracks is known, the parameter estimation error can be quantified directly. Our approach reveals how key variables, such as the track length, the frame interval and the choice of fitting equation, affect the estimated rates. Consequently, *HOT-POT* can be used to select imaging parameters before an experiment to optimise the data analysis for specific constructs. In particular, *HOT-POT* enables the user to select appropriate conditions depending on the relative lengths of the translation reporter (*e*.*g*., SunTag) and protein of interest. We challenged *HOT-POT* on live data from cell culture and developing *Drosophila* embryos, showing that it can be used with a range of experimental systems. *HOT-POT* is open-source and is available via a web user interface in Docker, or via Python scripts with worked examples in GitHub.

## Results

### HOT-POT: a tool to plan, simulate and analyse translation kinetics

Live imaging of nascent protein makes it possible to follow translation at single translation sites (Wu et al., 2016; Yan et al., 2016; Wang et al., 2016; Morisaki et al., 2016; Pichon et al., 2016). As each tag repeat emerges from the ribosome, a fluorescently labelled detector, e.g. scFv-GFP, binds the tag. Then, the fluorescence of a translation site, or polysome, reflects the number and progress of ribosomes on the mRNA. Over time, the fluctuations in the fluorescent signal reflect the ribosomal activity: the intensity rises when new ribosomes initiate and synthesise the tag+protein, and drops when the ribosomes complete translation and release the nascent protein (Fig 1A-B). Extracting translation kinetics such as the elongation rate *k* and initiation rate *c* from these fluorescence traces relies on autocorrelation analysis. The accuracy of the estimates depends on choices made before and after imaging: the fitting equation; the length of the tracks; and the time between frames. To understand more explicitly the impact of these choices on translation parameter estimation, we developed *HOT-POT*.

*HOT-POT* is organised into independent modules. The *Simulate* module generates synthetic tracks of individual polysome fluorescence dynamics for a given construct (tag length *χ*_*s*_, protein length *χ*_*p*_, number of repeats *N*) and given kinetic parameters (*k, c*) (Fig 1A), with optional noise and ribosome exclusion. Our simulated tracks have known parameters, so can be used to benchmark acquisition parameters and analysis choice. This step is independent of the later modules, so, for example, tracks can be generated through other approaches (Aguilera et al., 2019). The *Choose* module helps select the fitting equation, by showing the contribution of each term of the autocorrelation function for the construct of interest (see next section). It also can advise on suitable selection of track length and frame intervals. The *Analyse* module computes the autocorrelation function from the live imaging data and fits for the elongation rate *k* and initiation rate *c* (Fig 1B). This module can do this for individual tracks or after pooling the autocorrelation functions of several tracks. Each module displays its results graphically so that the parameters and fits can be checked and results are exported as CSV files (Fig 1C).

Below, we use *HOT-POT* to address important challenges in extracting kinetic parameters of translation: (1) which fitting equation to use for a given construct; and (2) how track length and temporal resolution affect the estimates. We present illustrative examples to demonstrate the ability of *HOT-POT* to reliably estimate translation kinetic parameters from live-cell imaging data.

### Linking fluorescence autocorrelation to translation kinetics

We model the fluorescence of a translation site as the sum of contributions from independently translating ribosomes (see also Supplementary Material)(Coulon and Larson, 2016; Wu et al., 2016; Morisaki et al., 2016; Aguilera et al., 2019). Below, we highlight the elements required to extract kinetic parameters from fluorescence tracks.

The total fluorescence intensity of one polysome (*I*(*t*)) is equal to the sum of the contributions from all the ribosomes (denoted by *φ*) currently translating the mRNA:

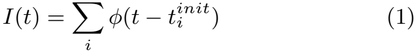

where 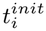 denotes the initiation time of translation (Fig 1B). Here, we draw 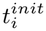 from a Poisson process with the initiation rate *c*, and each ribosome’s translation is assumed to be independent of the others. A track is a subpart of the fluorescent intensity of one polysome *I*(*t*), of a length *T* with a frame interval denoted by *dt*.

The autocorrelation curves *G*(*τ*) are generated from the intensity time series *I*(*t*) as (Fig 1B):

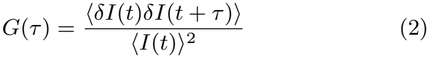

with *δI*(*t*) = *I*(*t*)−⟨*I*⟩. Importantly, the biophysical model of translation can describe the behaviour of *G*(*τ*) (Larson et al., 2011). The exact fitting function *G*_*exact*_(*τ*) is constructed from transitions between tag *G*_*sl*_(*τ*), transitions in the protein region *G*_*PoI*_ (*τ*), and cross-terms between these two *G*_*mix*_(*τ*) (Fig 2A), where we present the full form for each term in the Supplementary Material. Important parameters include: *N* , the number of repeats in the tag domain; *M* , the number of tags in the protein region; *τ* , the autocorrelation delay; *k*, the elongation rate; and *c*, the initiation rate. *M* is defined as *M* = *χ*_*p*_*/s*, where *χ*_*p*_ is the length of the protein, *s* the length of one tag. The total length of the tag+protein is defined as *L* = *χ*_*s*_+*χ*_*p*_. The elongation rate *k* is given in terms of *tag/sec*, with the elongation rate defined as *aa/sec* = *k* · *s*.

**Figure 2.**
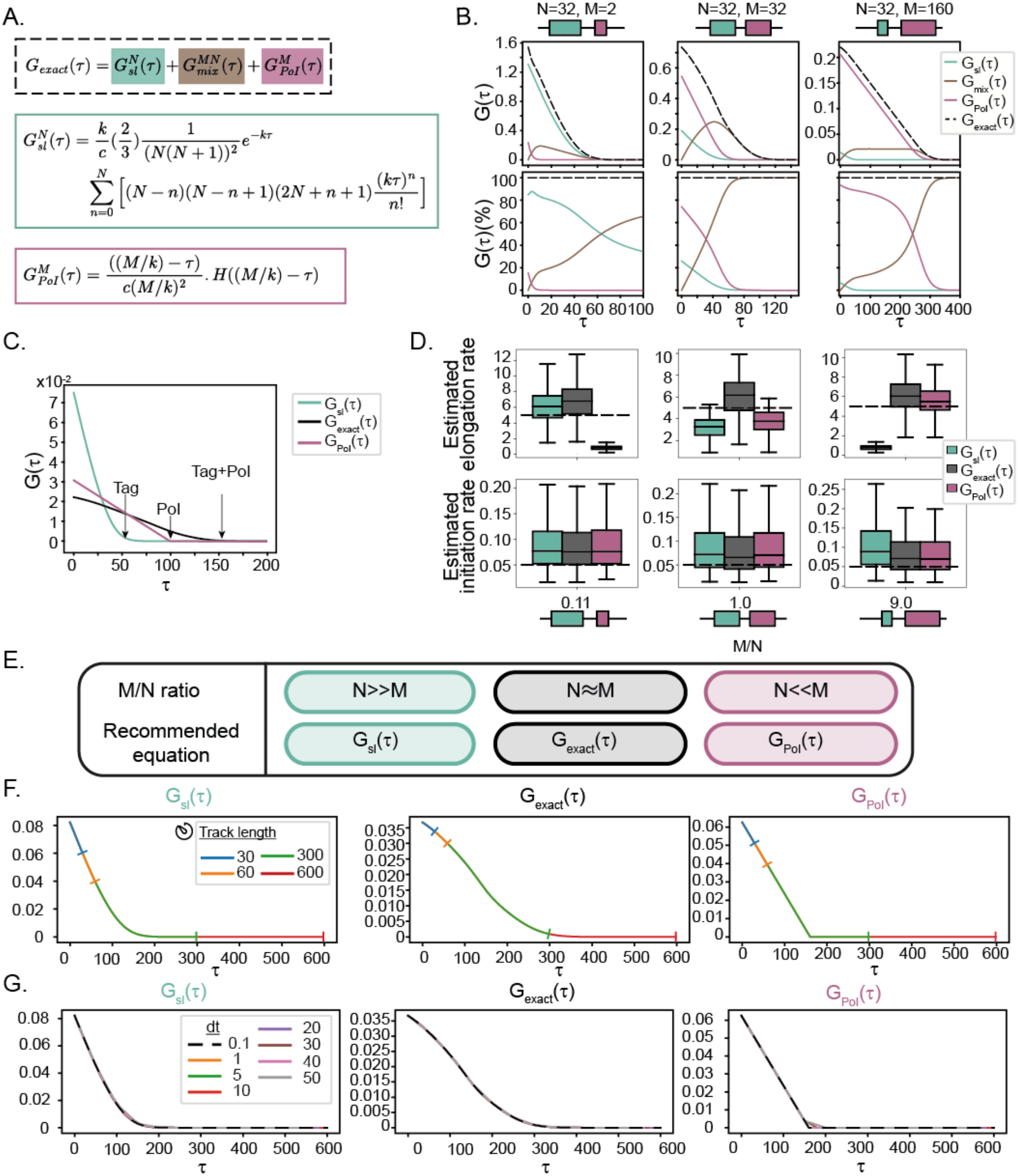
The impact of acquisition settings on kinetic parameter estimation. **A**. Equations used to fit the autocorrelation curve. (Top) Construction of *G*_*exact*_ from the constitutive terms, up to normalisation factors (see Supplementary Material). Green and magenta boxes show the approximate forms in the regimes *N > M* and *M > N* respectively. **B**. Absolute value (top), and percentage (bottom) of the relative contribution of each term of *G*_*exact*_(*τ*) for three different ratios of protein/tag size *M/N*. **C**. Plot of the three fitted equations, using an elongation rate of *k* = 15 *aa/sec*, initiation rate *c* = 0.33 *ribosome/sec*, protein length *M* = 62(1500aa), tag length *N* = 32 (796aa, number of tag = 32). The time to translate the tag is 53*sec*, the protein is 100*sec*, the tag+protein is 153*sec*. Black arrows represent the moment where the curve reaches the asymptote 0, which corresponds to the time required to translate either the tag region, the protein region or both. **D**. Box plots of the estimated elongation rate (top) and initiation rate (bottom) for three different ratios of protein/tag size *M/N* and for the three fitted equations, using synthetic tracks as reference (*k* = 5*aa/sec, c* = 0.05*ribosome/sec*, protein length *M* = 4, 20, 36(200, 1000, 1800aa), tag length *N* = 36, 20, 4 (1800, 1000, 200aa, number of tag = 36, 20, 4)). **E**. Summary table of the recommended equation based on the *M/N* ratio. **F**. Profile of the autocorrelation curves for different track lengths for *G*_*sl*_ (left), *G*_*exact*_ (middle), and *G*_*PoI*_ (right) (*N* = 32, *M* = 32, *χ*_*s*_ = 800*aa, χ*_*p*_ = 800*aa k* = 5*aa/sec, c* = 0.1*ribosome/sec*). **G**. Profile of the autocorrelation curves (as in **F**) for different time steps.

*G*_*exact*_(*τ*) can be simplified in specific parameter regimes, when the protein length is significantly larger than the tag (*N* ≪ *M*) or *vice versa* (*N* ≫ *M*) (Morisaki et al., 2024; Dufourt et al., 2021; Wu et al., 2016) (Fig 2B-C, Fig S1A, see Supplementary Material for details). For *N* ≫ *M* , the tag approximation equation *G*_*sl*_(*τ*) should be preferred:

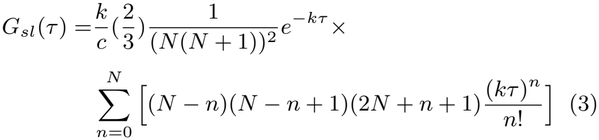

For *N* ≪ *M* , the protein approximation equation *G*_*PoI*_ (*τ*), should be preferred:

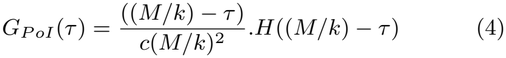

where, *H* is the Heaviside step function, which is 0 when *M/k* < *τ* and 1 when *M/k* ≥ *τ*. This linear approximation is commonly used to estimate kinetic parameters (Bellec et al., 2026; Dufourt et al., 2021; Wu et al., 2016).

In practice, the protein of interest is often much longer than the tag (*N* ≪ *M*). To maximise the fluorescent signal, researchers tend to choose long genes, which can load a large number of ribosomes, such as *DYNC1H1* (Pichon et al., 2016). Some endogenous transcripts are also intrinsically long, as for the SunTag-*sog* reporter in *Drosophila*, where *N* ≪ *M* (Pizzey et al., 2025). In this regime, the protein approximation *G*_*PoI*_ (*τ*) is appropriate, which explains its broad use (Dufourt et al., 2021; Morisaki et al., 2016; Wu et al., 2016). However, this is not always the case: shorter proteins, or longer tag arrays used to increase the signal (e.g. 32× or more SunTag repeats), can bring the ratio *M/N* close to 1, as is the case for *Ki67* in (Pichon et al., 2016), or even in principle *M/N <* 1 for small proteins.

The exact solution used to fit tag-reporter autocorrelations was derived for transcription reporters, with stem loops placed in the 5′ UTR of long genes (Larson et al., 2011), *i*.*e*., *M > N*. However, these equations need to be adapted when *M* ≤ *N*. The cross terms (*G*_*mix*_(*τ*)) count pairs of time points at which a ribosome is still translating the tag at time *t* and has entered the protein region at *t* + *τ*. When *M < N* , the protein region is too short to hold all ribosomes leaving the tag at once. By the time ribosomes that started at the beginning of the tag have finished translating it, those that started near its end have already left the mRNA (Fig. S1C). In the Supplementary Material we provide *G*_*mix*_ for the cases *M* = *N* and *M < N*. It is important to use the correct description, as significant errors in parameter estimation can occur otherwise (Fig. S1D-E).

To test how the choice of the equation between *G*_*sl*_(*τ*), *G*_*exact*_(*τ*) and *G*_*PoI*_ (*τ*) affects the translation kinetic estimates, we simulated synthetic fluorescence tracks for different ratios of *M/N* , and fitted each set of tracks with the three equations: the tag approximation *G*_*sl*_; the exact solution *G*_*exact*_; and the protein approximation *G*_*PoI*_ (see Supplementary Material for details). As expected, when *M/N* ≪ 1, *G*_*sl*_ was a good approximation to the simulated autocorrelation function. Likewise, when *M/N* ≫ 1, *G*_*PoI*_ was a good approximation to the simulated autocorrelation function. In both cases, using the wrong approximate equation underestimated translation rates, especially the elongation rate. However, for *M* ≈ *N* , when the tag array (e.g. SunTag) and protein were similar in size, then the full solution *G*_*exact*_(*τ*) was preferable. The two approximate equations *G*_*sl*_(*τ*) and *G*_*PoI*_ (*τ*), typically underestimated parameters, though they were good estimates in the appropriate *M/N* regime (Fig 2D-E, Fig S1A,F). This synthetic environment also provided a foundation for testing the impact of track length and temporal resolution on translation kinetic parameter estimation (Fig 2F-G).

### Image acquisition settings bias kinetic parameter estimates

Acquisition settings shape the range of kinetic parameters that can be reliably inferred from live imaging data (Aguilera et al., 2019). However, how track length, frame intervals and the relative size of *M/N* impact parameter estimation remains poorly characterised. Here, we used *HOT-POT* to address this challenge in a range of experimentally-relevant conditions.

### Short tracks overestimate elongation and initiation rates

First, we assessed the impact of the track duration on the fitting equations themselves. We used synthetic tracks that mimicked the experimental data so that we had a ground-truth with which to compare how changes in tracking conditions altered parameter estimation. We considered track lengths ranging from 30*sec* to 600*sec* with a frame interval *dt* of 1*sec*. This choice covered tracks both shorter and longer than the time to translate one protein of a given size (defined by *L/k*, where *L* is the total length of the tag array+protein *χ*_*s*_ + *χ*_*p*_). We found that, even when using the exact solution, short tracks systematically overestimated both elongation and initiation rates. Indeed, short tracks tended to introduce a bias as the autocorrelation function was undersampled. In particular, the tail of the autocorrelation function carries information required to accurately estimate *k* (Fig 2F).

We further explored how the duration and the temporal resolution of the track impacted the parameter estimation in all three conditions for *M/N* ((i) ≪ 1; (ii) ∼ 1; (iii) ≫ 1), while keeping the elongation rate *k* and initiation rate *c* constant (Fig 3A). Given the range of *M/N* , we used *in silico* tracks ranging from 30*sec* to 3600*sec* with a frame interval *dt* of 1*sec*. Our analysis revealed that track lengths longer than the time required to completely translate one tag+protein resulted in more accurate estimations for both translation initiation and elongation rates (Fig 3B). These results and previous work (Aguilera et al., 2019) suggest that reliable estimation of kinetic parameters can only be inferred with track lengths that are longer than the time required to translate a single protein.

**Figure 3.**
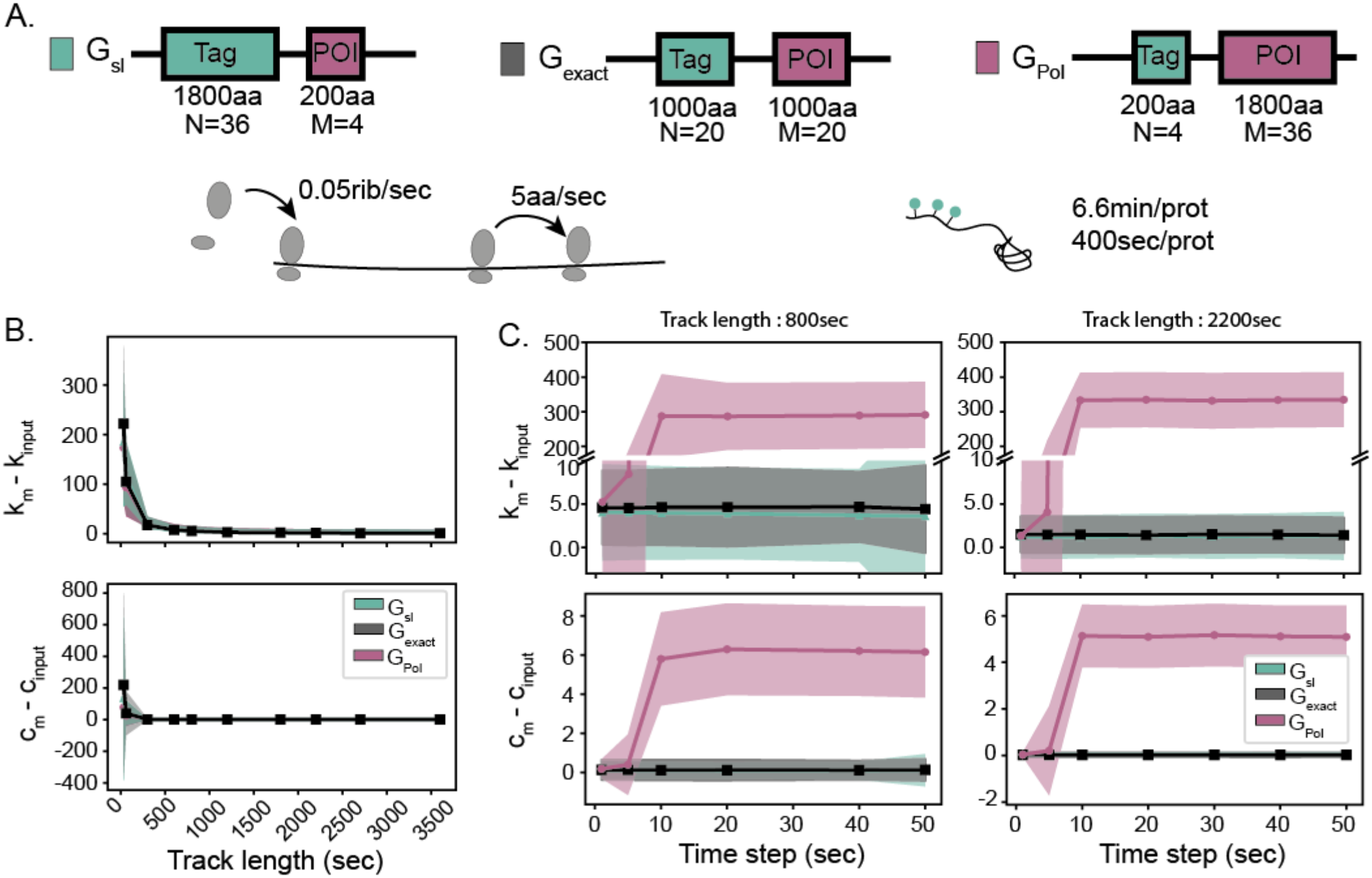
Track length and frame interval bias kinetic estimates. **A**. Description of the input parameters used in the *in silico* tracks. **B**. Estimation of the elongation rate (top) and initiation rate (bottom) for different track length using the input value in A. (n=100 per condition, dt=1*sec*). **C**. Estimation of the elongation rate (top) and initiation rate (bottom) for different time step using the input values shown in A. (n=100 per condition).

In practice, we recommend that users first estimate the time required to translate their tag+protein (*T*_*tag*+*protein*_ = *L/k*) using an elongation rate from the literature or from pilot data. This gives a minimal duration a track must be to be kept for analysis. For example, for the 32×SunTag-LacZ reporter used in *Drosophila* embryos (Fig 5D; *L* = 1843*aa*), assuming *k* ≈ 5*aa/sec* gives *T*_*tag*+*protein*_ ≈ 368*sec*. Traces shorter than about 7.5*min* should therefore be excluded or stitched (see below) before fitting (Bensidoun et al.).

**Figure 4.**
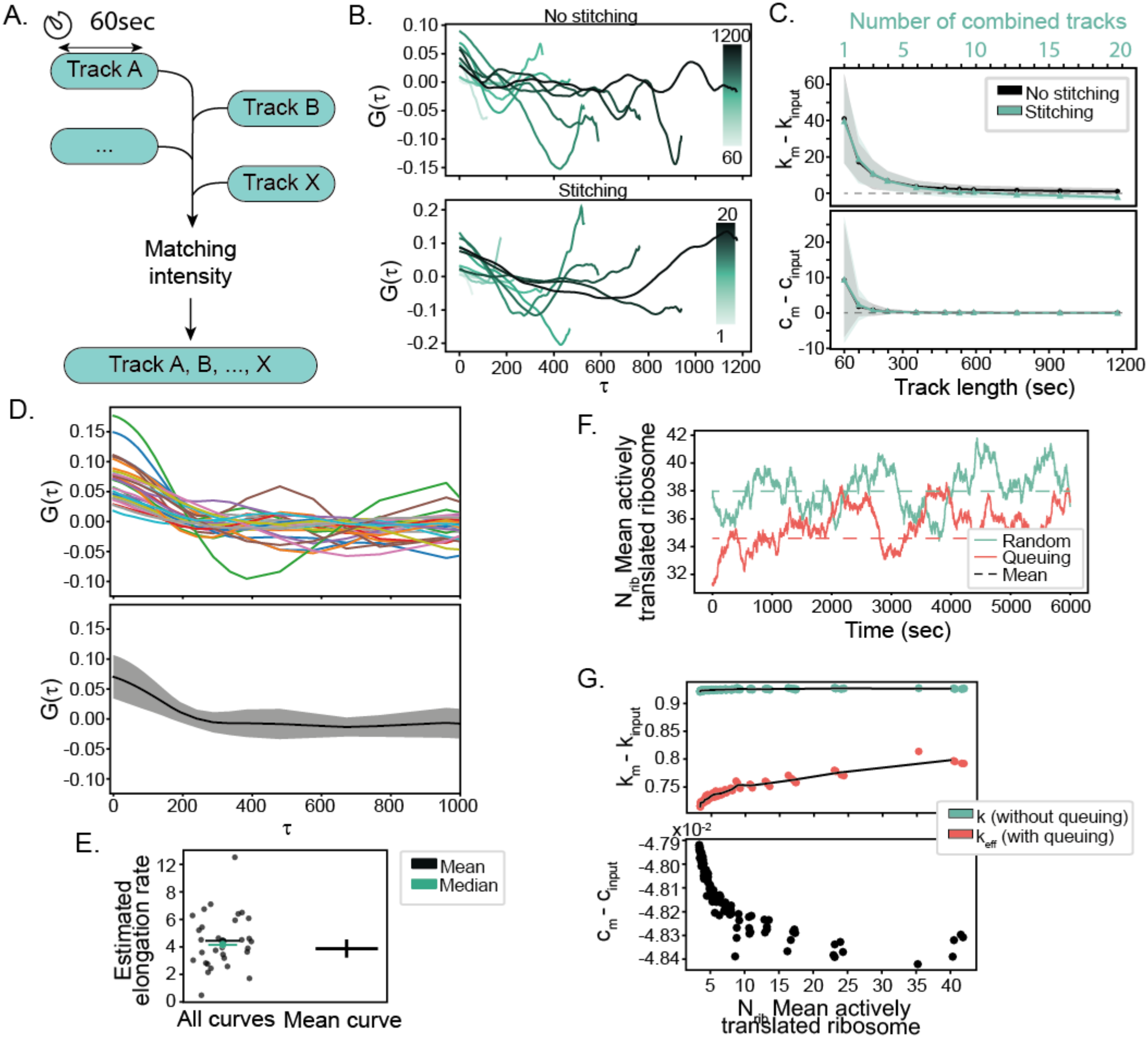
The effect on parameter estimation of track stitching, averaging, and ribosome queuing. **A**. Explanation scheme of the track stitching. **B**. Top: Autocorrelation curves for unstitched track of different length. Bottom: Autocorrelation curves for stitched tracks. The base length is 60*sec*. **C**. Estimation of the elongation rate (top) and initiation rate (bottom) for unstitched tracks and for different number of stitched track (*n* = 50 per condition, *k* = 5*aa/sec, c* = 0.05*ribosome/sec, N* = 32, *M* = 48, *L* = 2000, *χ*_*s*_ = 800, *χ*_*p*_ = 1200, base track length used for stitching: 60*sec*, equation: *G*(*τ*)_*exact*_). **D**. Top: Example of autocorrelation curves *G*(*τ*) from several simulations with the same input parameters. Bottom: Average autocorrelation curve *G*(*τ*) from the curve display in the top graph. **E**. Estimation of the elongation rate for each or for the average autocorrelation curve. Frame interval: 3*sec*. **F**. Number of active ribosome with (red) or without (green) queuing over time. **G**. Estimation of the elongation rate (top) and initiation rate (bottom) for ribosome queuing or not.

**Figure 5.**
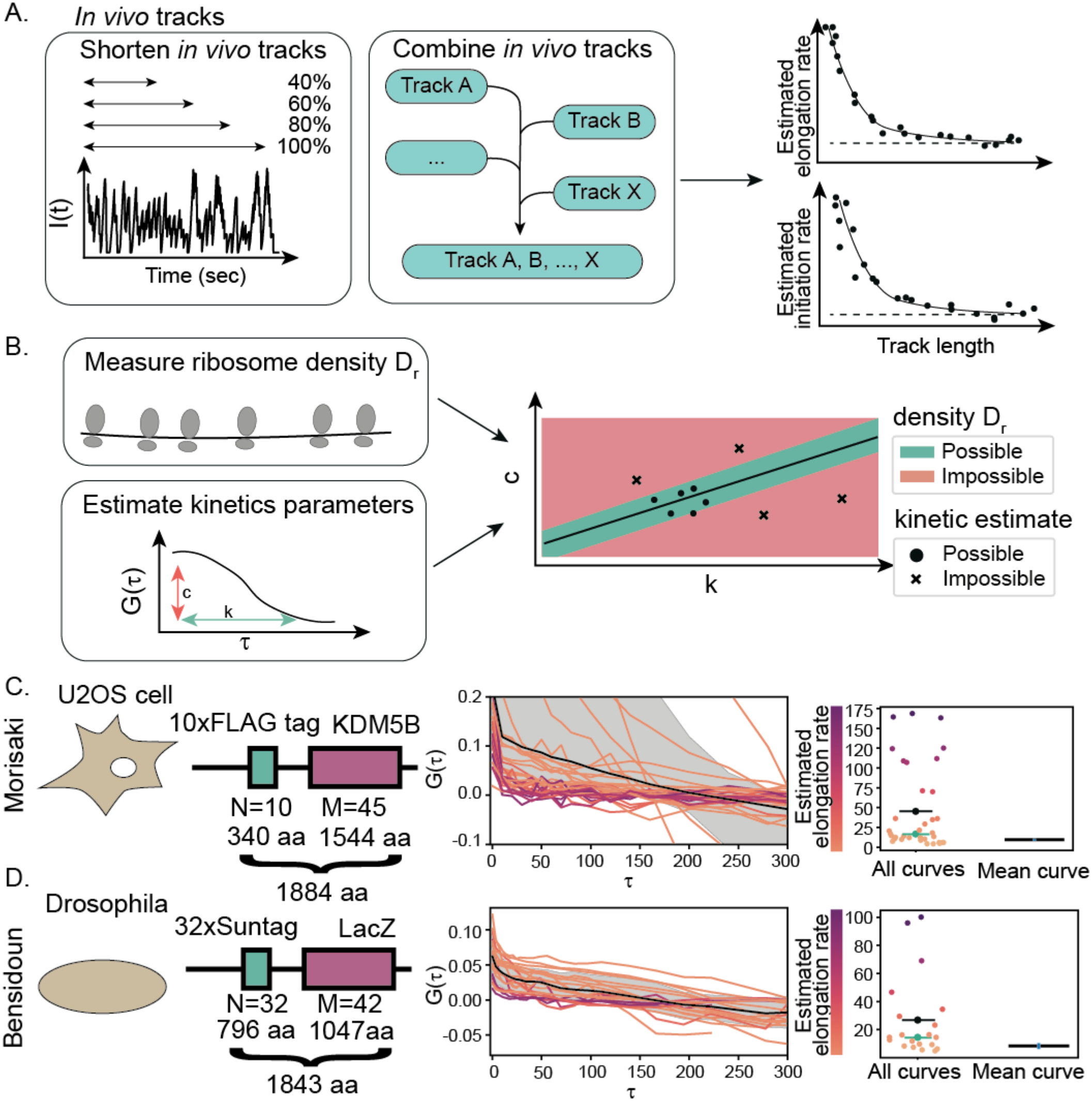
Assessing estimation confidence and using HOT-POT on in vivo data. **A**. Outline of approach to assess confidence in the parameter estimates from using tracks of different length. **B**. Assess confidence in the estimates by using the ribosome density measurement. **C-D**. (left): Scheme of the *in vivo* data with the tag construct. (middle) : The autocorrelation curves and the average (black) from intensity fluctuation data. (right) Estimation of the elongation rate based on the estimation of all curves or on the mean curve. (Morisaki: n=38, Bensidoun: n=20) Green point represents the median, and black represent the mean.

### The temporal resolution of image acquisition biases estimates of elongation and initiation rates

Next, we compared several temporal resolutions from 1*sec* to 50*sec*. As in the previous section, each construct was fitted with its suitable equation (Fig 3A): the tag approximation *G*_*sl*_(*τ*) when the tag dominates (*M/N* = 0.11), the exact solution *G*_*exact*_(*τ*) when tag and protein are of similar size (*M/N* = 1), and the protein approximation *G*_*PoI*_ (*τ*) when the protein dominates (*M/N* = 9). We found that altering the temporal resolution did not appear to affect the parameter prediction for *G*_*exact*_ and *G*_*sl*_ (Fig 3C). However, the parameter estimation from *G*_*PoI*_ was heavily impacted by the frame interval (Fig 3C). These observations can be explained by considering how often the intensity signal is sampled compared with how fast it fluctuates (Supplementary Material). Excluding *τ* = 0, which carries uncorrelated measurement noise (Aguilera et al., 2019; Coulon and Larson, 2016) may reduce this bias. We recommend having several time points capturing the translation of the tag part (*i*.*e*., the part involving fluorescence change). Otherwise, the fitting can lead to significant over-estimation of the kinetic parameters unless properly controlled.

### A priori acquisition guidelines for reliable estimates

A key advantage of *HOT-POT* is that the user can perform *in silico* experiments prior to undertaking the (time-consuming and more challenging) live experiments. The user can input pilot acquisition information, or previously published rates for similar processes. They can then explore how experimental variables, such as temporal resolution, impact the inferred kinetic parameters. In particular, this approach enables the user to make informed estimates of the minimum track lengths, and imaging conditions required in order to extract reliable parameter estimations.

To conclude, the recommended parameters can be generated directly from an initial estimate of the rate. From our simulations, we recommend starting points of:

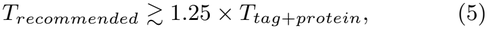

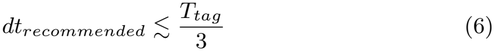

where, *T*_*tag*+*protein*_ and *T*_*tag*_ are the time required to translate the tag+protein and the tag respectively.

### Stitching short tracks might rescue parameter estimation accuracy

In general, faithfully tracking a polysome for a long time is challenging in cells, particularly when mRNA are not artificially anchored. To bypass this problem, we asked whether track length could be artificially increased by combining two or more individual tracks (Fig 4A, Supplementary Material). These tracks are selected at random from the set of available tracks and therefore generally originate from different polysomes. Using our synthetic tracks, we explored the possibility of recovering accurate parameter estimates from randomly stitched tracks (and compared with estimates from unstitched tracks of equivalent length). For track stitching, we used tracks with a base length of 60*sec*. First, we observed no clear differences in the autocorrelation curves’ shape between unstitched and stitched tracks of the same length (Fig 4B). As noted above, we observed an improvement in the predicted parameter estimation as the duration of the tracks increased (Fig 4C, black curve). The same trend was observed for stitched tracks, a convergence towards the expected value as the track length increases. This suggests that combining tracks may enable recovery of parameter estimates (Fig 4C, green curve, Fig S2B-C). We also asked if the number of stitched tracks impacted the parameter estimation. For a total track length of 1200*sec*, we stitched between 2 and 80 tracks together, meaning the length of each stitched track was between 600*sec* and 15*sec*. We see a decrease in parameter estimation quality with more tracks (Fig S2D-E). Therefore, over-stitching can introduce additional artefacts.

Stitching tracks together can help when individual tracks are too short, but it changes what is being measured and it should be used with caution. As the tracks likely come from different mRNAs, stitched tracks are no longer single-polysome measurements; and the resulting estimate describes an ensemble of polysomes. This is based on two assumptions: (1) all polysomes are at steady state, with no change in the translation dynamics regime during the acquisition; and (2) all combined tracks are independent realisations of the same kinetic process. Neither is guaranteed *in vivo*. Translation kinetics can change over developmental time or with the cell cycle; and identical mRNAs can be translated at different rates depending on their subcellular environment, for example apical versus basal domains or ER-associated versus cytosolic polysomes (Bensidoun et al.). Stitching tracks from such different contexts would average out precisely the differences under investigation and would bias the estimate. Further, our simulation data are a best-case scenario, since all simulated tracks share identical parameters. Therefore, we recommend stitching only tracks acquired under the same condition, from comparable cells and from the same subcellular region; or as a preliminary result to calibrate the experimental condition.

### Fit-then-average vs average-then-fit: a trade-off between noise and heterogeneity

To estimate the kinetic parameters from experimental data, we can either: (1) fit the autocorrelation of each track separately (Dufourt et al., 2021); or (2) average the autocorrelation curves and fit the averaged curve once (Morisaki et al., 2016)(Fig 4D-E). The two approaches can lead to different estimates of the translation kinetic parameters. Averaging the autocorrelation curves before fitting reduces the noise, but it assumes that all tracks share the same underlying kinetics. If elongation and initiation rates vary between cells or polysomes, then the pooled curve is a mixture of different decays, and the fit returns a single effective value without revealing these subgroups. Fitting individual tracks is therefore preferable when heterogeneity is suspected, as it preserves any variability. In practice, fitting individual tracks first and checking whether the distribution of estimated rates is unimodal can help to decide which approach is appropriate.

### Correcting for ribosome occupancy on densely loaded RNAs

The analysis above assumed ribosomes act independently: each initiation event takes place independently of the previous one; and each ribosome elongates at rate *k* regardless of the ribosomes ahead. The density of ribosomes on a polysome can be estimated from the fluorescence of a polysome *I*_*p*_ and the fluorescence of a single protein *I*_*sp*_ (Pichon et al., 2016; Wu et al., 2016; Yan et al., 2016; Aguilera et al., 2019):

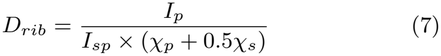

The number of ribosomes on the mRNA is N_rib_ = D_rib_ × *L*. Depending on the ribosome density, ribosomes can queue behind each other and/or collide with one another (Ciandrini et al., 2013; Reuveni et al., 2011). Such dynamics can be included in the model, by allowing ribosomes to move at rate *k* only if the next site is unoccupied. The initiation rate is given by 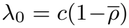 where 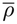 is the mean occupancy density. At steady state, the effective elongation rate reduces to:

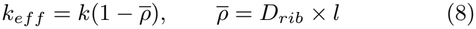

where *l* is the ribosome footprint (Fig 4F-G) (Reuveni et al., 2011; MacDonald et al., 1968). When accounting for ribosome density, we saw that the actively translated ribosomes decreased with the increase of the ribosome footprint (Fig S2A).

### Assessing confidence in parameter estimates

Thus far, our analysis has involved comparing model fits to synthetic traces for which the reference truth was known. In practice, analysing a real trace does not have such reference values for determining whether an estimate is reliable. Here, we outline how *HOT-POT* can be used to assess the reliability of parameter estimation.

First, we used real tracking data to generate synthetic data sets. We truncated and stitched experimentally measured tracks to create tracks of different lengths and subsequently estimate the elongation rate. This approach showed improving parameter estimation with track length (Fig 5A). This result is consistent with the simulated data shown in (Fig 3B).

Ribosome density can impact kinetic parameter estimation. It can be estimated *in vivo*, which provides an independent check that the estimated elongation and initiation rates are compatible with a specific ribosome density (Pichon et al., 2016; Yan et al., 2016; Wang et al., 2016; Bensidoun et al.). For given rates *k* and *c*, the mean number of ribosomes on one mRNA is:

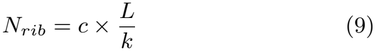

The measured ribosome density constrains the combinations of *k* and *c* that are compatible with the given number of ribosome *N*_*rib*_. Using *HOT-POT*, we can compare the parameter estimates against plausible regimes, helping to increase the confidence in the estimations (Fig 5B).

### Applying HOT-POT to in vivo translation imaging data

Having benchmarked performance of *HOT-POT* against *in silico* data, we next challenged the software with experimental datasets acquired in two contexts: (A) translation live imaging data from human cultured cells imaged with a widefield fluorescence microscope (Morisaki et al., 2016); and (B) from live *Drosophila* embryos, imaged with lattice light sheet microscopy (Bensidoun et al.).

For Dataset A (FLAG tag reporter, 10 tag repeats, *χ*_*s*_ = 340*aa, χ*_*p*_ = 1544*aa, L* = 1884*aa, M* = 45, *N* = 10; average track length *T* = 1917 ± 746*sec*, temporal resolution *dt* = 10*sec*), we first asked whether the fitted elongation rate from previous work (11*aa/sec*) met our recommended criteria: temporal resolution *dt*_*recommended*_ ≤ 10.3*sec*; and track length *T*_*recommended*_ ≥ 214*sec*. The ratio *M/N* = 4.5 indicated the *G*_*PoI*_ equation was appropriate (Fig 5C left). We next used HOT-POT to fit individual tracks. This gave a median elongation rate of 16.7*aa/sec* (mean = 45*aa/sec*), above the value reported by Morisaki *et al*. As was done in their paper, by averaging all curves *G*(*τ*) before fitting gave 9.45 ± 0.7*aa/sec*, closely matching the published estimate, *k* = 10 ± 2.3*aa/sec* (Fig 5C right). Interestingly, in this data set there appeared to be a small number of tracks with substantially larger elongation rates. This suggests that there are either: (i) issues with the experiment, where erroneous signal is being interpreted as a translation event; (ii) that there exists a pool of transcripts that are translated significantly faster than the average translation behaviour; or (iii) tracking errors caused aberrant tracks.

For Dataset B (SunTag reporter in *Drosophila*, 32 repeats, *χ*_*s*_ = 796*aa, χ*_*p*_ = 1047*aa, L* = 1843*aa, M* = 42, *N* = 32; average track length *T* = 648 ± 288*sec*, temporal resolution *dt* = 3.47*sec*), we first asked whether the fitted elongation rate from previous work (11*aa/sec*) met our recommended criteria: temporal resolution *dt*_*recommended*_ ≤ 24*sec*; track length *T*_*recommended*_ ≳ 200*sec*. The ratio *M/N* = 1.3 indicated the *G*_*exact*_ equation was appropriate. Individual-track fitting gave a median elongation rate of 14.5*aa/sec* (mean = 26.8*aa/sec*), while averaging curves before fitting gave 8.3±1*aa/sec* (Fig 5D). Interestingly, both datasets have similar estimates for the median elongation rate of around 15*aa/sec*.

In both datasets, fitting individual tracks overestimated the elongation rate relative to the curve-averaged estimate, consistent with our simulated results. These findings reinforce the fact that both methods (single track and average curve analysis) should be used to analyse the data, as they both give interesting information. The variability between tracks may reflect genuine biological heterogeneity — such as subcellular position, cell cycle stage, or local translational environment — rather than estimation noise alone, a factor worth considering in future analyses. As more data is collected, we can begin to address whether the data sets can be categorised into two (or more) different groups representing different translation dynamics (*e*.*g*., potential differences in translation rates between apical and basal cellular domains)(Bensidoun et al.).

## Conclusions

Here, we have presented *HOT-POT*, an open-source tool to simulate, plan and analyse live-imaging measurements of translation *in vivo*. Using synthetic data with known parameters, we were able to show that the accuracy of the estimates depended on: (1) the choice of the fitting equation; (2) the track length; and (3) temporal resolution. In particular, we found that the ratio *M/N* , i.e., the size of the protein of interest relative to the tag array, strongly affects how reliably translation parameters can be inferred. This ratio determines which fitting equation is appropriate, and using the wrong one leads to meaningful errors. Short tracks tended to overestimate the elongation rate. Stitching short tracks helped to correct this bias, but needs to be used carefully. For example, this approach assumes stitched tracks can approximate the long-term behaviour of a single polysome, which is unlikely. Altogether, these results give simple acquisition guidelines that can be applied before an experiment.

Several computational tools have been developed to interpret live single mRNA translation imaging. rSNAPsim simulates the single-molecule translation dynamics of a codon-dependent model (Aguilera et al., 2019). It takes into account elongation rates, tag array position, and ribosome dynamics and predicts the intensity profiles and autocorrelation functions for a given construct. HOT-POT is a complementary tool, as it asks how acquisition and analysis choices affect estimates of the elongation and initiation rates. The biases that we have highlighted are expected from signal-processing theory, which shows that parameter estimates are biased from finite or undersampled tracks (Coulon and Larson, 2016). HOT-POT can quickly quantify these effects *in silico* specifically for translation reporters. This enables the user to explore parameter estimation for their specific construct and imaging settings before collecting data. We note that *G*_*exact*_ treats elongation through each tag-sized segment as a single exponential step, whereas elongation in our simulations is deterministic. This likely biases *k* about 5% (Supplementary Material) (Larson et al., 2011).

There are limitations to *HOT-POT*. It relies on the biophysical model that assumes a steady state regime with constant elongation and initiation rates, independent ribosome activity, no ribosome pausing/fall off, and a rapid release of the nascent peptide (Pizzey et al., 2025; Maillard et al., 2025). Including ribosome footprint and collision showed that this bias is likely not significant at small ribosome densities while it will matter for highly occupied RNA (Mitarai et al., 2008; Reuveni et al., 2011; Aguilera et al., 2019). Further, it has been shown that ribosomes can work together to ensure fast and efficient translation (Madern et al., 2025). The modular nature of *HOT-POT* means that it is, in principle, straightforward to include more complex dynamics. Indeed, it can be extended to analysis of similar data types, such as transcription dynamics.

The guidelines in Eqs. 5–6 depend on the elongation rate, the quantity being measured. Using a single literature value both to set the acquisition and to judge the results risks a circular argument, in which the data returns a value close to the assumption, because the assumption shaped the data. As we have shown here, short tracks and coarse sampling both bias *k* upwards (Fig 3B–C). An overestimated prior therefore leads to acquisition settings that inflate the estimate and appear to confirm it. However, conversely, an underestimated prior leads to conservative settings that reveal the error. We therefore recommend using *HOT-POT* to evaluate potential imaging setting across the full plausible range of kinetic parameters, for example *k* from 1 to 30 aa/s. Experiment design should then select settings that satisfy the conditions Eqs. 5–6 throughout that range. We note that for Dataset A, a frame interval of 10 s satisfies Eq. 6 only for *k* ≤ 11.3*aa/s*; this is near the reported value. For Dataset B, both criteria hold for 4 ≲ *k* ≲ 75*aa/s*. There are further checks that can be done on the data. First, truncating the measured tracks (Fig 5A) tests directly whether the estimates have converged. Second, the ribosome density (Fig 5B) is measured independently of the autocorrelation and constrains the combination *cL/k*. Finally, the guidelines should be re-evaluated with the fitted parameters. If the fitted *k* violates the original criteria then the parameter estimate for *k* should be treated as an upper bound only. *HOT-POT* supports this workflow: simulations can be run over a range of (*k, c*) values before acquisition, so that the chosen settings are robust to the unknown parameters.

The equations used to fit the autocorrelation curve apply to a”classic” tag+protein reporter construct/experiment. They assume constant initiation rate, every ribosome that begins translation also completes it and the nascent protein produced is immediately released. These assumptions do not hold for all experimental designs. For example, Madern *et al*. have recently developed a new method to extract translation kinetics using circular mRNA (Madern et al., 2025). In this design, ribosome binding, unbinding and release of nascent protein occur differently, so the equations used here would need to be modified. The modular design of *HOT-POT* and open source software means that it can be readily adapted to extract kinetics from this (and other) approaches.

As more experimental data is collected, the predictive power of *HOT-POT* will improve. *HOT-POT* relies on the accuracy of the underlying biophysical model. As more data emerges, we can refine the model and enable different scenarios to be considered. By making the consequences of acquisition and modelling choices explicit, *HOT-POT* aims to make estimates of translation kinetics more transparent and comparable between studies.

## Author contributions statement

S.T., P.B., M.L. and T.E.S. designed the project. S.T. developed the software. S.T. generated the simulation model. P.B. performed the *Drosophila* experiments. S.T. performed the data analysis and visualisation. S.T. and T.E.S. wrote the first draft of the manuscript, with all authors contributing to the final submitted version.

## Acknowledgements

We acknowledge the Montpellier Resources Imagerie facility (France-BioImaging) for imaging and the Biocampus *Drosophila* facility of Montpellier for fly food. We thank the Morisaki-Stasevich and Tanenbaum labs for sharing their data. We thank Kristen Panfilio for her comments on the manuscript and advice on naming the tool.

