## Supplementary Material for "HOT-POT: guiding the acquisition and analysis of live imaging data to infer translation kinetics"

*Biorχiv*, , , 1–9


#### Mathematical model of polysome fluorescence

We model the translation of a protein fused with a tag region as a stochastic model (Larson et al., 2011; Coulon and Larson, 2016; Choi et al., 2022; Wu et al., 2016). The fluorescence contribution of a single translated protein was divided into two parts: a tag phase during which fluorescence increased linearly with time, and protein phase, during which fluorescence reached its maximum brightness and remained constant (Fig. S1B). For a single ribosome initiated at time $t_i^{init}$, its fluorescence contribution at time $t$ is given by:

$$\phi(t - t_i^{init}) = \begin{cases} \frac{N\theta k}{\chi_s} \times (t - t_i^{init}), & 0 < (t - t_i^{init}) \leq \chi_s/k \\ \\ N \times \theta, & \chi_s/k < (t - t_i^{init}) \leq (\chi_s + \chi_p)/k \end{cases} \tag{1}$$

where $\chi_s$ and $\chi_p$ are the lengths of the tag-repeat array and protein (in amino acids), respectively; $k$ is the elongation rate (aa/sec); $\theta$ is the brightness of a single fluorescent tag; and $N$ is the number of tag repeats. Elongation speed was assumed constant over time. Fluorescence traces were generated at a small time step resolution to avoid discretisation artefacts, then subsampled to the time step of interest.

In simulations, the autocorrelation lag $\tau$ was treated as a discrete time shift in units of the sampling interval $dt$. Autocorrelation curves were fitted following the Levenberg-Marquardt algorithm. The elongation rate $k$ is related to dwell time by:

$$k = \frac{L}{\tau_c} \tag{2}$$

where $L$ is the gene length (aa) and $\tau_c$ is the dwell time. Table 1 lists the parameters and factors used to generate tracks.

#### Generating the autocorrelation curve

We assume that any photobleaching correction and/or background subtraction intensity have been done prior the analysis. The intensity fluctuation trace is autocorrelated using the multi-tau algorithm developed by Paul Müller (Müller).

#### Exact and approximate autocorrelation fitting equations

In previous studies, three equations have been described to determine the kinetics of translation or transcription that we refer to here as: exact equation, approximate tag equation, approximate protein equation (Morisaki et al., 2024; Dufourt et al., 2021; Wu et al., 2016). Larson *et al.* (Larson et al., 2011) state the approximate protein equation is suitable for long genes. However, ”long” was not rigorously quantified, nor has it been established when this approximation is preferable to the exact equation. All equations assume that ribosomes translate independently.

The exact fitting function $G_{exact}(\tau)$ is composed of three terms: transitions within the tag array; transitions in the protein region; and cross-terms between the two.

© The Author(s) 2026. Copyright and licence statements to be updated by the publisher during production.

$$
\begin{aligned}
G_{exact}(\tau) = {} & \frac{ke^{-k\tau}}{c\left(\frac{N(N+1)}{2} + NM\right)^2} \Big[ \\
& G_1(\tau) + G_2(\tau) + G_3(\tau) + G_4(\tau) + G_5(\tau) \Big]
\end{aligned}
\tag{3}
$$

Each $G_x(\tau)$ term is defined as follows for $M > N$:

$$
\begin{aligned}
G_1(\tau) &= \sum_{n=0}^{N} (N-n)(N-n+1) \frac{(2N+n+1)}{6} \frac{(k\tau)^n}{n!} \\
G_2(\tau) &= N \sum_{n=0}^{N} n \frac{(2N-n+1)}{2} \frac{(k\tau)^n}{n!} \\
G_3(\tau) &= N^2 \frac{N+1}{2} \sum_{n=N+1}^{M} \frac{(k\tau)^n}{n!} \\
G_4(\tau) &= N \sum_{n=1}^{N-1} n \frac{(1+n)}{2} \frac{(k\tau)^{M+N-n}}{(M+N-n)!} \\
G_5(\tau) &= N^2 \sum_{n=0}^{M} (M-n) \frac{(k\tau)^n}{n!}
\end{aligned}
\tag{4}
$$

where $N$ is the number of tag, $M$ is the number of tag in the protein region, $k$ is the elongation speed and $c$ is the initiation rate. $M$ is defined as $M = \chi_p/s$, where $\chi_p$ is the length of the protein and $s$ the size of one tag. When $M = N$, the term $G_3(\tau) = 0$. For the case $M < N$, $G_1$ and $G_5$ remain unchanged but now:

$$
\begin{aligned}
G_2(\tau) &= N \sum_{n=0}^{M} n \frac{(2N-n+1)}{2} \frac{(k\tau)^n}{n!} \\
G_3(\tau) &= \frac{N}{2} \sum_{n=M+1}^{N} M(2N+M+1-2n) \frac{(k\tau)^n}{n!} \\
G_4(\tau) &= N \sum_{n=1}^{M-1} n \frac{(1+n)}{2} \frac{(k\tau)^{M+N-n}}{(M+N-n)!}
\end{aligned}
\tag{5}
$$

To briefly explain these equation forms. When $M < N$, the protein region is too short to hold all ribosomes leaving the tag at once. By the time ribosomes that started near the beginning of the tag have completed it, those that started near its end have already finished the protein. This results in dimmer positions as the count over position increases; the number of tag–protein pairs at lag $n$ falls linearly with $n$ for $M < n \leq N$.

Two simplified equations follow from Eq. (3), retaining only term $G_1(\tau)$ or $G_5(\tau)$; by neglecting either the protein region or the tag array region respectively.

$$
\begin{aligned}
G_{sl}(\tau) = {} & \frac{k}{c} (\frac{2}{3}) \frac{1}{(N(N+1))^2} e^{-k\tau} \\
& \sum_{n=0}^{N} \left[ (N-n)(N-n+1)(2N+n+1) \frac{(k\tau)^n}{n!} \right]
\end{aligned}
\tag{6}
$$

$$
G_{PoI}(\tau) = \frac{((M/k) - \tau)}{c(M/k)^2} . H((M/k) - \tau) \tag{7}
$$

In this context, the elongation rate $k$ is in unit of $tag/sec$. The elongation rate in $aa/sec$ is recovered as $k \cdot s$.

### Contribution of each term across the full range of $M/N$

The relative contribution of the tag array, cross, and protein terms to the autocorrelation decay depends on the ratio $M/N$ rather than on their absolute length. To evaluate this, we fixed the number of tag repeats ($N = 32$) and varied protein length

($M = 2, 32, 160$). For a long protein ($M = 160$), the protein term accounted for more than 95% of the autocorrelation decay. For a short protein ($M = 2$), the tag array term dominates. When the protein and tag region were comparable in length ($M = N$), the protein term explained approximately 75% of the decay, while the tag array part explains about 25% of the autocorrelation decay (Fig. 2B). This shows that the “long” gene criterion for using an approximation is a statement about $M/N$.

To visualise the differences between the three equations, we plotted them using identical input values of $N$, $M$, $k$ and $c$. Each curve reached its asymptote (0) at the time required to translate either the tag array, protein or both parts, according to their respective equation $G_{sl}$, $G_{PoI}$, $G_{exact}$ (Fig. 2C).

Fig. S1F shows how the shape of each fitting equation depends on the underlying kinetic parameters, plotting $G_{sl}(\tau)$, $G_{exact}(\tau)$, and $G_{PoI}(\tau)$ for a range of initiation rates $c$ and elongation rates $k$. Varying $c$ rescales the curve amplitudes without changing their characteristic decay time, whereas varying $k$ changes the decay timescale directly.

Finally, we note that $G_{exact}$ treats each tag-length segment as a single exponential step; *i.e.,* it assumes an Erlang-distributed dwell time. Our simulations (*e.g.*, SI Eq 1) use a fixed elongation time. This mismatch biases $k$ up by about 5% and $c$ by about 2%, for any $M/N$ ratio.

### Ribosome footprint

To account for the physical footprint of ribosomes on the mRNA, we extended the independent-ribosome model by discretising the mRNA into sites $j = 1, ..., L/l$, where $l$ is the ribosome footprint and $L = \chi_s + \chi_p$ is the total coding length. The mean occupancy $\rho_j(t)$ of each site is then given by:

$$\frac{d\rho_j}{dt} = \lambda_{j-1}\rho_{j-1}(1 - \rho_j) - \lambda_j\rho_j(1 - \rho_{j+1}) \tag{8}$$

with a jump rate $\lambda_j = k/l$ and the requirement that the next position is free ($\rho_{j+1} = 0$).

### Mechanism of track stitching

The tracks were stitched at random from a list of tracks. In order to avoid any discontinuity in the fluorescence, at the concatenation junction, the second track was shifted in intensity such that its first point matched the last point of the previous track. Then, the first point of the second track was removed before stitching to limit any artefact. This approach can change the global mean of the tracks, which is why we suggest limiting this approach to data exploration rather than rigorous estimation of parameter values.

| **Symbol** | **Meaning** | **Units** |
| --- | --- | --- |
| $L$ | Total coding length of the mRNA (tag+protein) | aa |
| $\chi_s$ | Coding length of the tag repeats | aa |
| $\chi_p$ | Coding length of the protein region | aa |
| $s$ | Length of one tag repeat | aa |
| $N$ | Number of tag repeats in tag array | - |
| $M$ | Number of tag-repeat equivalents units in protein region, $M = \chi_p/s$ | - |
| $k$ | Elongation rate | aa/sec |
| $c$ | Initiation rate | ribosome/sec |
| $\tau$ | Autocorrelation time lag | sec |
| $\theta$ | Brightness of one fluorescent tag | a.u. |
| $\phi(t)$ | Fluorescence contribution profile by a single ribosome | a.u. |
| $I(t)$ | Total measured fluorescence of one polysome | a.u. |
| $T$ | Length of one track | sec |
| $dt$ | Sampling interval value or time step | sec |
| $T_{recommended}$ | Length of the recommended track | sec |
| $T_{tag}$ | Duration to translate the tag array | sec |
| $T_{tag+prot}$ | Duration to translate the tag array + protein | sec |
| $dt_{recommended}$ | Recommended sampling interval value or time step | sec |
| $I_p$ | Fluorescence of one polysome | a.u. |
| $I_sp$ | Fluorescence of a single protein | a.u. |
| $N_{rib}$ | Number of ribosome on one mRNA | ribosome/RNA |
| $D_{rib}$ | Ribosome density | ribosome/aa |
| $l$ | Ribosome footprint | aa |
| $\overline{\rho}$ | Mean ribosome occupancy density | |
| $k_{eff}$ | Elongation rate corrected for ribosome queuing | aa/sec |
| $\tau_c$ | Ribosome transit time $= L/k$ | sec |

**Table 1.** List of parameters with their associated meaning and unit.

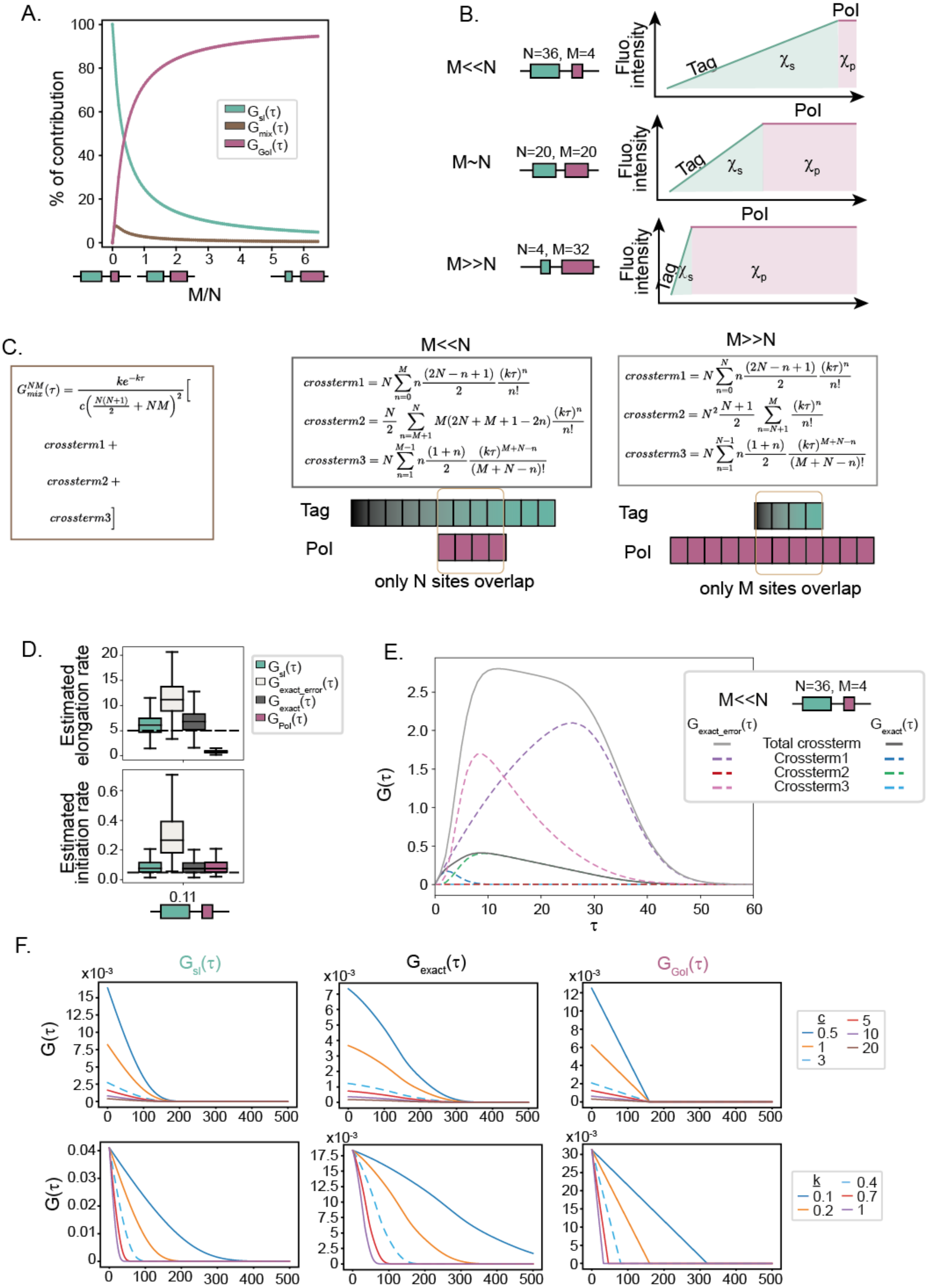


**Figure S1 Selecting the appropriate fitting equation.** **A.** Contribution of each term of $G_{exact}$ for different ratio of $M/N$. The pink and green curves represent the approximations $G_{PoI}$ and $G_{sl}$ respectively. **B.** Fluorescent profile of one translated tag+protein, for different protein and tag length $M$ and $N$. **C.** Cross-correlation terms for the exact equation $G_{exact}(\tau)$ (left). Change in the cross-correlation terms for $M << N$ (middle) and $M >> N$ (right). **D.** For $M << N$, estimated elongation (top) and initiation (bottom) rate using the two version of $G_{exact}(\tau)$. **E.** Contribution of each cross-correlation terms using the two version of $G_{exact}(\tau)$. **F.** Profile of the $G_{sl}$, $G_{exact}$ and $G_{PoI}$ equation when varying the initiation rate $c$ (top) or the elongation rate $k$ (bottom).

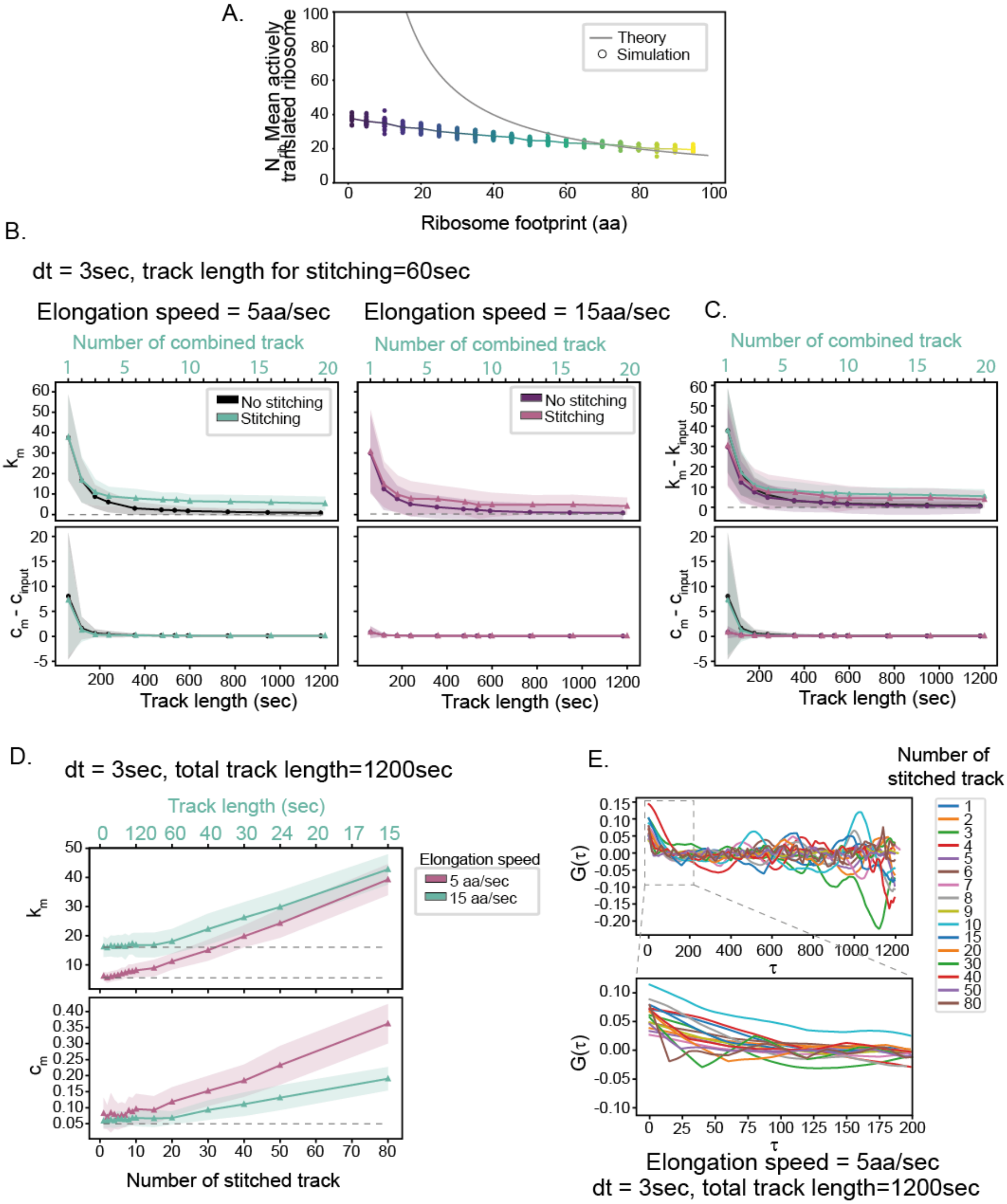



**Figure S2 The ribosome footprint and the impact of combining tracks.** **A.** Number of actively translated ribosomes relative to the ribosome footprint in theory (grey line) and in the simulation (coloured dots). **B.** Estimated elongation (top) and initiation (bottom) rates for two expected elongation speeds (left: $5aa/sec$; right $15aa/sec$) for a different number of combined tracks. Base track length is $60sec$. **C.** Merged graphs from **B**. **D.** Elongation (top) and initiation (bottom) rates relative to the number of tracks stitched for a fixed total track length of $1200sec$; and for two different input elongation rates (purple: $5aa/sec$, green: $15aa/sec$). **E.** Example profiles of the autocorrelation curves for different track stitchings. Bottom graph is a zoom of the top graph highlighted in the grey box.

### Tutorial on installing and using Docker and HOT-POT

#### Install Docker

Install docker: https://www.docker.com

#### Get and install HOT-POT

In Docker Desktop, go to the Images tab and click on ”Search images to run”

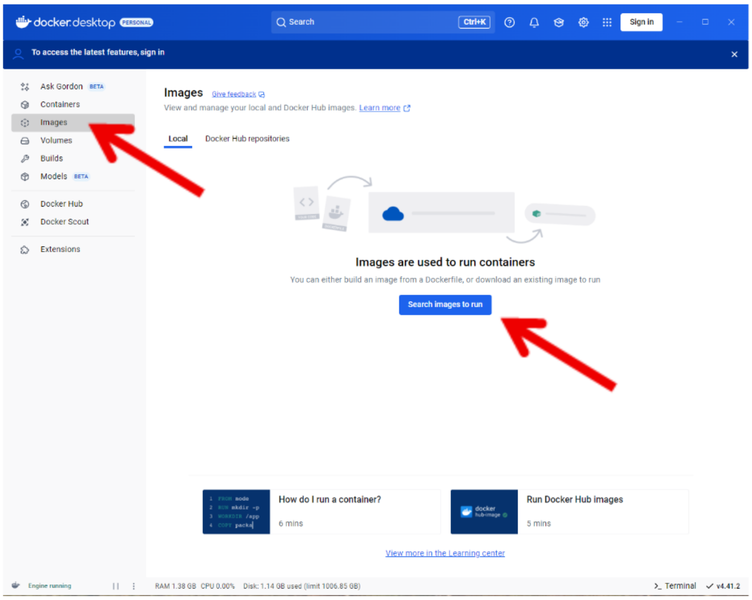


search for “hot-pot” and click on Pull button (download takes several minutes).

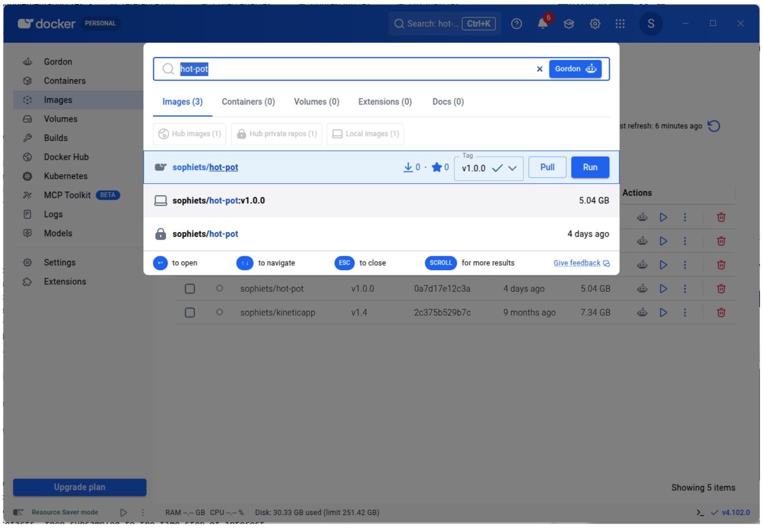


When it is done, you should see this:

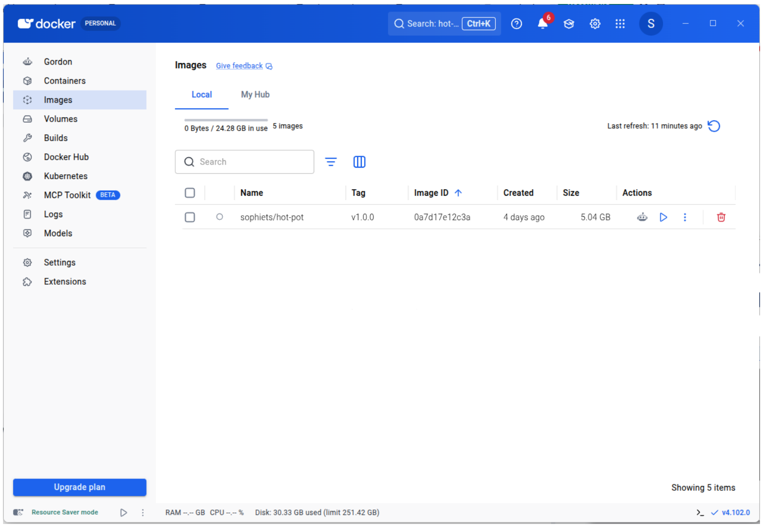


#### Start hotpot

Once the image has downloaded, click the run (| >) button next to it.
A small window opens:

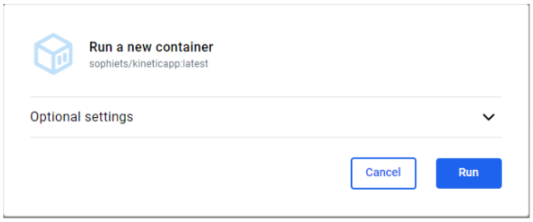


In the ”Run a new container” dialog, expand Optional settings and enter 5001 in the Host port field, then click Run.

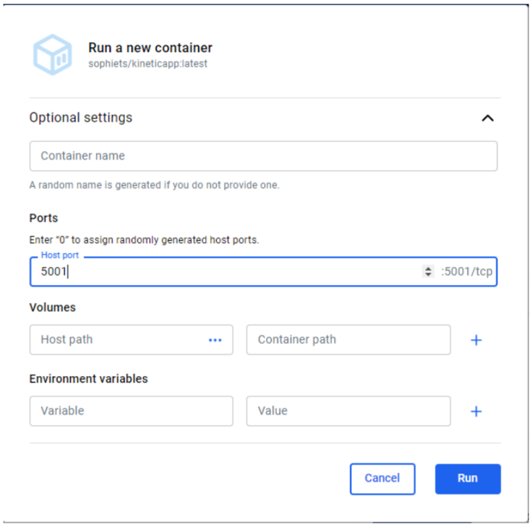


Confirm the container is running in the Containers tab (image sophiets/hot-pot). If so, this means that you have successfully started the application.

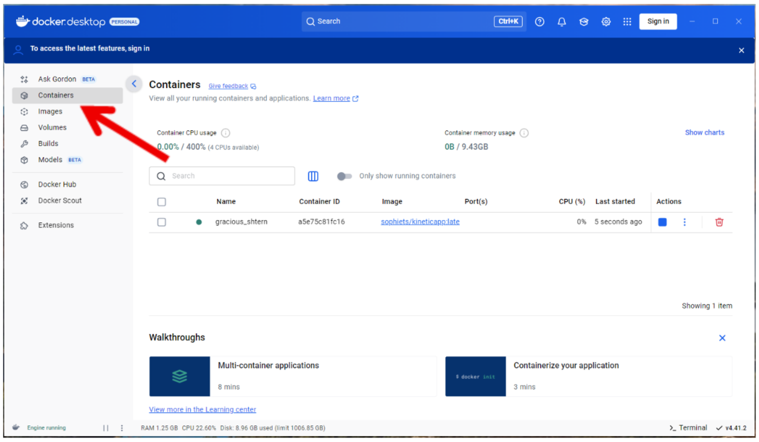


Open a web browser and navigate to 127.0.0.1:5001 to access the HOT-POT interface.

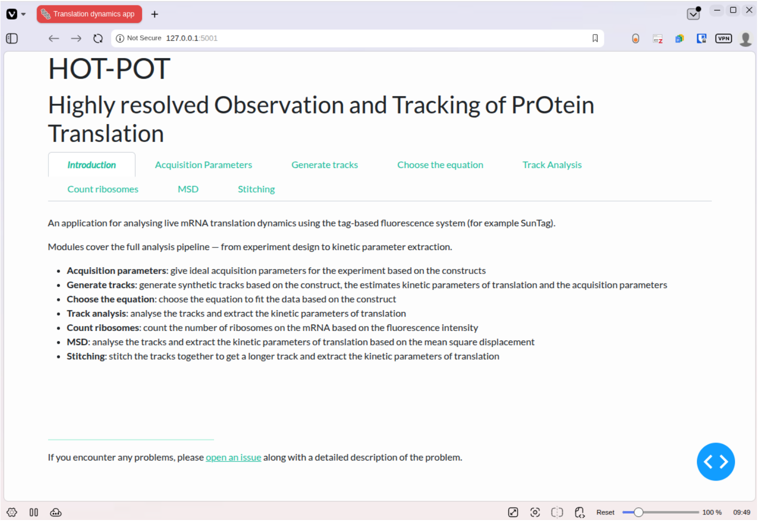
